# Effects of distraction and interruption on auditory working memory across the adult lifespan

**DOI:** 10.64898/2026.12.18.775091

**Authors:** Mert Huviyetli, Ezgi Ay, Gizem Güner, Gamze Nas Özütemiz, Hasan Colak

## Abstract

Everyday listening often requires some information to be held in mind while being exposed to other sounds. Some of these sounds must be ignored (distraction), whereas others require a response (interruption). Older adults are thought to be particularly vulnerable to such external interference, but whether this vulnerability extends to auditory working memory remains unclear. Here we examined how distraction and interruption affect auditory working memory (AWM) across the adult lifespan, and whether AWM under interference relates to speech-in-noise perception. Sixty adults aged 20–71 years with no more than mild hearing loss completed an amplitude-modulation (AM) rate matching task, in which they retained the AM rate of a noise over a 6.75-s interval and reproduced it with a slider. In the Distractor condition, an irrelevant AM noise was presented during the retention interval; in the Interrupter condition, the same noise had to be monitored for a target tone. We found that both forms of interference reduced AWM performance, and interruption was more disruptive than distraction, although most of the disruption arose from the intervening AM sound itself. AWM performance also declined with age, but interference costs were similar across the age range, and the age-related decline remained after accounting for audiometric hearing thresholds. Importantly, neither baseline AWM performance nor interference costs were related to speech performance in noise. These results suggest that aging reduced the performance of AWM but not its vulnerability to interference, and neither measure accounted for individual differences in speech-in-noise perception in our sample.

## Introduction

Everyday listening often takes place in complex and crowded acoustic environments, where listeners must continuously manage competing auditory sources. This may involve responding to external interferences such as interruptions, which capture attention and require a response, while resisting distractions, which capture attention but must be ignored (Clapp et al., 2010). Dealing with these interferences relies on working memory (WM) to maintain task-relevant information and on attentional control processes to protect this information from interference and restore it following disruption (Gazzaley et al., 2005; Baddeley, 2012; Gazzaley and Nobre, 2012; Mishra et al., 2013).

WM refers to the cognitive processes involved in the temporary storage and manipulation of information, allowing it to remain active and readily accessible (Baddeley, 2003; 2012; Ma et al., 2014). Its relevance to everyday listening is intuitive: listeners must retain and integrate successive speech elements over time while processing incoming acoustic information. These demands may become particularly pronounced in noisy listening environments (Gordon-Salant and Cole, 2016), where relevant speech information must be maintained despite interference from competing sounds (Rönnberg et al., 2013; Rönnberg et al., 2019). Successfully coping with such interference may therefore depend, in part, on the capacity to maintain task-relevant information and the attentional control processes that protect it from distraction. However, the relationship between WM and speech-in-noise performance is not entirely consistent across the literature. Several studies have reported that better WM performance is associated with better speech-in-noise performance, and meta-analytic evidence supports a significant relationship between these two (Akeroyd, 2008; Kraus et al., 2012; Dryden et al., 2017; Yeend et al., 2019; Kim et al., 2020; Lad et al., 2020; Giroud et al., 2021; Lad et al., 2024; Benzaquén et al., 2025). Conversely, other evidence has found weak or non-significant associations, particularly among younger adults with normal hearing (Füllgrabe and Rosen, 2016; Davidson and Souza, 2024; DiNino et al., 2025). One explanation is that the contribution of WM may depend on listener characteristics and task demands, potentially becoming more apparent with increasing age, hearing difficulty, or greater signal degradation (Akeroyd, 2008; Füllgrabe & Rosen, 2016; Kim et al., 2020). Differences between WM measures may also contribute to these inconsistencies, as studies have used a variety of tasks, including reading span, listening span, digit span, and non-verbal measures, which differ in their processing demands and linguistic requirements. Overall, WM appears to be relevant to speech-in-noise listening, although the strength of its association with performance varies across populations and tasks.

Older adults may be particularly vulnerable to external interference during working memory (WM) maintenance. According to the inhibitory deficit account, aging can reduce cognitive inhibition—the ability to prevent irrelevant information from entering or remaining in WM (Hasher and Zacks, 1988). Consistent with this account, studies of visual WM have found that older adults show reduced suppression of task-irrelevant information during task (Gazzaley et al., 2005; Gazzaley et al., 2008; Jost et al., 2011). Indeed, Clapp et al. (2011) found that, following an interruption, older adults failed to re-establish the functional connectivity of the brain network supporting WM maintenance, suggesting difficulties in recovering from interruptions. Age-related increases in distractibility have also been reported in response to task-irrelevant auditory stimuli, particularly during visual task performance (Leiva et al., 2021). However, this difference in auditory distraction is not consistently observed across auditory tasks. Direct evidence comes from auditory WM study by Mishra et al. (2013), which asked participants to remember the direction of brief frequency sweeps and later decide whether a probe sweep matched it. They found that both distraction and interruption impaired performance in younger and older adults, but neither type of interference had an age effect. The authors suggested that age-related differences in susceptibility to interference may depend on the complexity and/or demand of the memory. Thus, although findings from visual WM and some auditory distraction paradigms suggest increased vulnerability to interference with age, whether this vulnerability extends to auditory WM remains unclear.

In the present study, we adapted an established auditory working-memory (AWM) task based on amplitude-modulated (AM) sounds (Lad et al., 2020; Colak et al., 2026). In the original task, participants were required to retain an AM sound across a silent delay period and then match its modulation rate. We extended this paradigm by introducing two types of auditory interference. In the distractor condition, participants heard an additional AM sound with acoustic properties similar to those of the target but a different modulation rate. This sound was irrelevant to the memory task and therefore had to be ignored. In the interrupter condition, participants were required to detect and respond to a target tone, temporarily diverting attention from the ongoing memory task. This manipulation allowed us to investigate how auditory interference affects AWM performance when listeners must either ignore an irrelevant sound or interrupt ongoing processing to respond to a task-relevant auditory event.

We hypothesised, first, that both types of interference would reduce WM performance, with interruption producing greater costs than distraction (Clapp et al., 2010; Mishra et al., 2013). Second, if age-related difficulties in suppressing irrelevant information and re-establishing memory representations extend to AWM, interference costs should be greater in older than younger adults, particularly in the interruption condition (Clapp and Gazzaley, 2012). Finally, we examined whether AWM performance with interferences explained additional variance in speech-in-noise thresholds beyond baseline AWM task.

## Materials and methods

### Ethics statement

The study was approved by the Baskent University Clinical Research Ethics Committee (Project number: KA24/358) and was conducted in accordance with the local legislation and institutional requirements. The participants provided their written informed consent to participate in this study.

### Participants

We collected data from 60 adults aged between 20–71 years (mean age = 42.9 years, 43 females) (Fig. 1). All participants reported no history of major surgery within the past two years and no known neurological disorders. Participants did not report hearing-aid use and were selected to include individuals with no worse than mild hearing loss, defined as a pure-tone average (PTA) threshold of 40 dB HL or less across frequencies from 250 Hz to 4 kHz (British Society of Audiology, 2018) in the better ear. Audiometric assessments were conducted for 0.125, 0.25, 0.5, 1, 2, 4, 6 and 8 kHz using an Interacoustics AC−40 audiometer paired with TDH-39 headphones. Mean better-ear PTA was 9.2 dB HL (SD = 8.6) (Fig. 1B-C).

**Figure 1.**
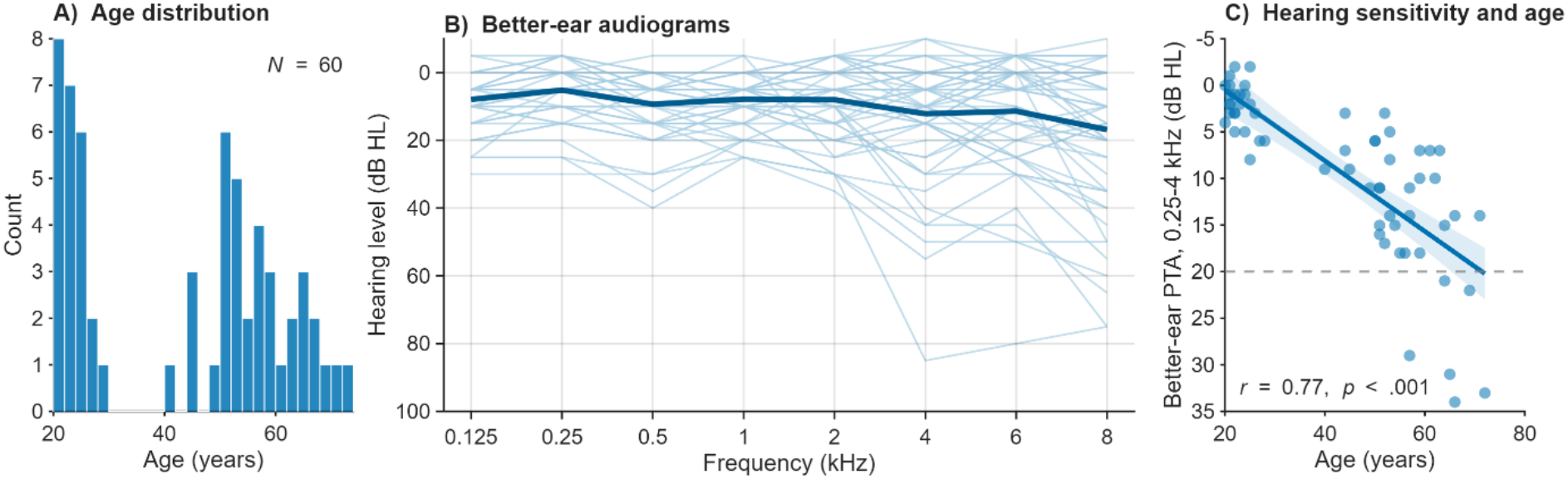
Age and hearing-threshold characteristics of the participants. **A)** The histogram shows age distribution of participants. **B)** Panel shows hearing level (dB HL) between 125–8000 Hz. Thin lines represent individual participants, and the thick line denotes the average. **C)** Panel shows the correlation with PTA and age. The dashed line represents the upper limit of clinically normal hearing (20 dB HL).

### Procedure

The experimental session lasted approximately 1 hour 30 minutes. Following the assessment of hearing thresholds, speech-in-noise performance was evaluated using the Hearing in Noise Test (HINT). After these assessments, participants completed the amplitude-modulated auditory working memory (AWM) task under three conditions: baseline (no interference), distractor, and interrupter. The three conditions were counterbalanced.

### Hearing in noise test (HINT)

Turkish version of the Hearing in Noise Test (HINT) was used to evaluate speech-in-noise performance (Cekic and Sennaroglu, 2008). Participants completed the test in a sound-attenuated room via AKG K52 headphones. The test uses lists of 20 short, syntactically simple sentences, each containing two to five words. During the test, participants listened to sentences presented in background noise and repeated each sentence aloud. A sentence was scored as correct when all of its words were repeated correctly. The noise-front condition was used, in which both speech and speech-shaped noise were presented from 0° azimuth. The noise level was fixed at 65 dB(A), while the software adaptively adjusted the speech level based on the participant’s responses. The speech level decreased after a correct response and increased after an incorrect response, with a 4-dB step size for the first four sentences and a final step size of 2 dB. The adaptive procedure determined the HINT threshold, defined as the SNR corresponding to 50% correct sentence repetition.

### Auditory working memory (AWM)

Auditory working memory (AWM) was assessed using an amplitude-modulation (AM) rate matching task across three experimental conditions: baseline, distractor, and interrupter. In each condition, participants were required to retain the AM rate of a target sound over a delay period and subsequently reproduce the remembered rate using a continuous slider-based matching procedure. The target stimulus was a 0.75-s amplitude-modulated white-noise sound with a modulation rate ranging from 5 to 30 Hz. The modulation rate varied in logarithmic steps, with successive rates generated by multiplying the preceding rate by 1.04. The starting phase of the sinusoidal modulator was held constant across stimuli. Figure 2 shows an illustration of the experimental design.

**Figure 2.**
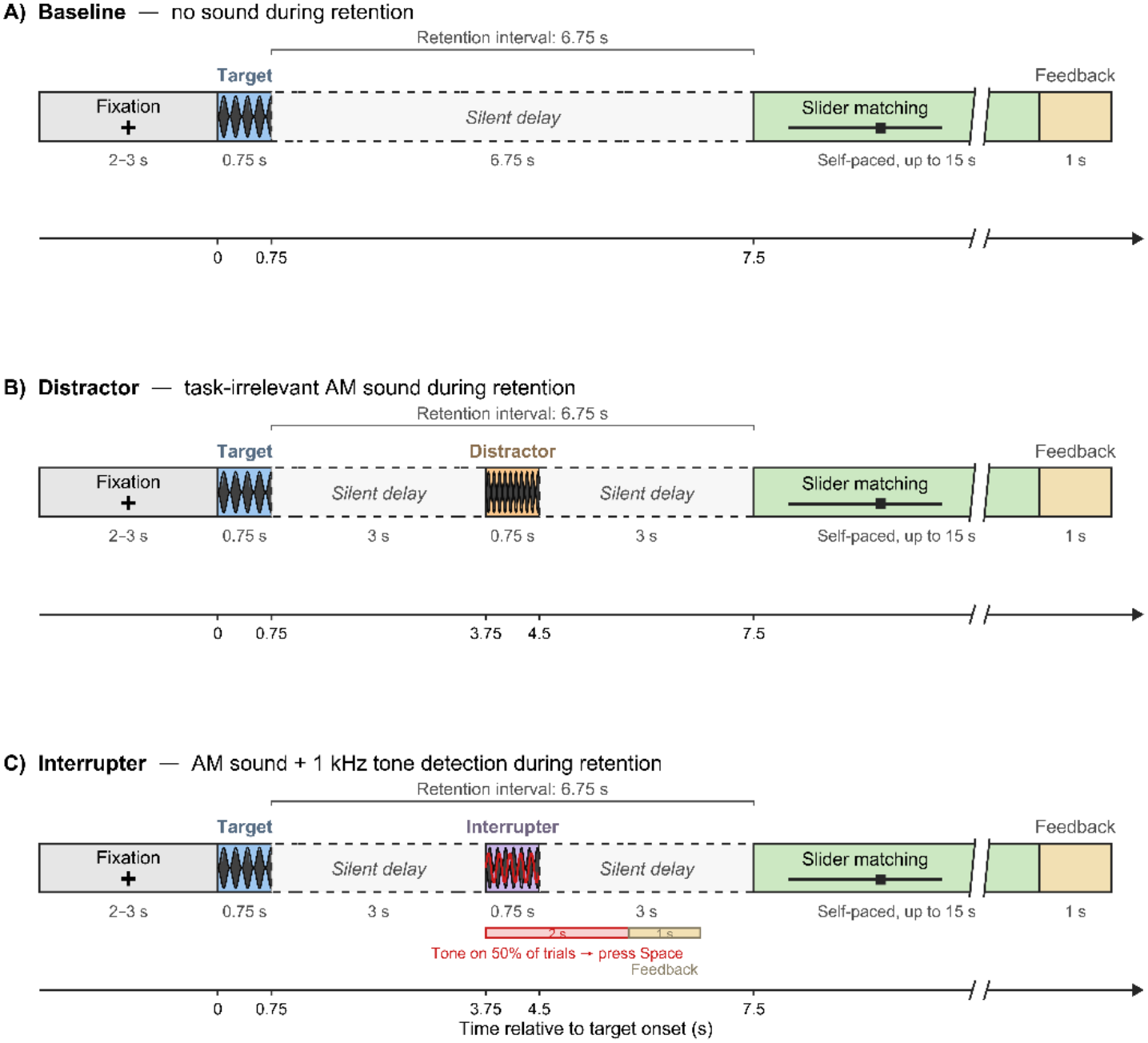
Experimental design of the auditory working memory task. **A)** Baseline: the retention interval was silent. **B)** Distractor: a task-irrelevant 0.75-s AM noise was presented in the middle of the retention interval (3.75–4.5 s after target onset) and had to be ignored. **C)** Interrupter: 0.75-s AM noise was presented in the middle of the retention interval (3.75–4.5 s after target onset), but participants had to monitor it for a 1-kHz pure tone

In all conditions, the target sound was followed by a 6.75-s interval before the matching phase. In the distractor condition, participants heard a 0.75-s irrelevant AM noise stimulus in the middle of this silent period. Participants were instructed to ignore this intervening sound and maintain the representation of the target. In the interrupter condition, the target was similarly followed by an additional 0.75-s AM noise stimulus presented in the interval. On each interrupter trial, this stimulus contained, with a probability of 50%, an additional 250-ms, 1000-Hz pure tone. The tone onset was randomised such that the tone neither began within the first 100 ms nor ended within the last 100 ms of the AM noise. The task was designed to be brief, enabling participants to temporarily shift their attention to the interrupter task and then return to the ongoing WM task. Participants were instructed to press the Enter key when they detected this additional tone; responses were recorded during a 2-s response period following the interrupter. The matching phase then followed.

For the matching procedure, participants adjusted a continuous 100-point slider to reproduce the remembered modulation rate. Although target rates were drawn from the overall 5–30 Hz range, the slider on each trial spanned only a 20-Hz-wide portion of this range. The position of this window was randomised on each trial, with the constraint that it always included the target rate. This randomisation was implemented to reduce potential learning effects associated with the position of the target on the slider. Each time the slider was moved, a new AM noise with the selected rate was generated and presented, allowing participants to listen to their selection and make further adjustments. Participants had up to 15 s to complete each matching trial.

The primary measure of AWM performance was precision. On each trial, the matching error was calculated as the log-ratio between the selected and the target modulation rate. Precision was quantified as the inverse of the standard deviation of these matching errors across trials, such that higher values indicated greater consistency and precision in reproducing the target modulation rate. Each condition comprised 60 experimental trials preceded by four practice trials.

### Statistical analysis

AWM performance and interference effects were analysed with a linear mixed-effects model in MATLAB (R2025b), with condition (Baseline, Distractor, Interrupter), age (continuous, mean-centred) and their interaction as fixed effects and a by-participant random intercept, fitted using restricted maximum likelihood. The significance of condition, age and their interaction was assessed with Type III F-tests, using effects coding and Satterthwaite-approximated denominator degrees of freedom. Pairwise differences between conditions were tested with model-based contrasts evaluated at the mean age. Baseline data were missing for two participants because of a technical problem. Their Distractor and Interrupter data were retained in the mixed-effects model. HINT data were missing for one other participant (aged 27 years). Analyses therefore included 60 participants for the mixed-effects models, 58 for analyses of interference costs, and 57 for analyses involving HINT. Effect sizes are reported as Cohen’s dz computed from the paired differences of participants with complete data, with percentile bootstrap 95% confidence intervals. The consistency of performance across conditions was quantified with the intraclass correlation (ICC) derived from the model variance components. The association between age and better-ear PTA was assessed with Pearson correlation. To examine the contribution of peripheral hearing sensitivity, better-ear PTA (0.25–4 kHz) was added to the model as a covariate, and its interaction with condition was tested.

Interference costs were calculated as Baseline minus Distractor or Interrupter precision, so that positive values indicate a decrement. Associations of each cost with age, PTA and HINT threshold, and of Baseline precision with HINT threshold, were assessed with Spearman rank correlations. Multiple comparisons were controlled with the Benjamini–Hochberg false discovery rate procedure, applied separately to the three condition contrasts and to the six cost correlations (two costs × three predictors).

## Results

### Auditory working memory performance declines with interference and age

The model revealed a significant main effect of condition, F(2, 118.3) = 28.51, p < .001. Compared with the Baseline condition, precision was significantly lower in both the Distractor (b = −0.041, SE = 0.008, t(118.5) = −5.29, FDR-p < .001, dz = 0.58, 95% CI [0.35, 0.89]) and the Interrupter condition (b = −0.057, SE = 0.008, t(118.5) = −7.34, FDR-p < .001, dz = 0.97, 95% CI [0.75, 1.25]). Precision was also lower in the Interrupter than in the Distractor condition (b = −0.016, SE = 0.008, t(118.1) = −2.07, FDR-p = .040, dz = 0.31, 95% CI [0.07, 0.57]) (Figure 3A). However, this additional cost of interruption (D-I) was smaller than the cost of distraction relative to Baseline (B-D) (difference = 0.016 vs 0.041; dz = 0.31 vs 0.58). This suggests that most of the disruption arose from the intervening AM sound itself, with the requirement to respond adding a smaller further cost.

**Figure 3.**
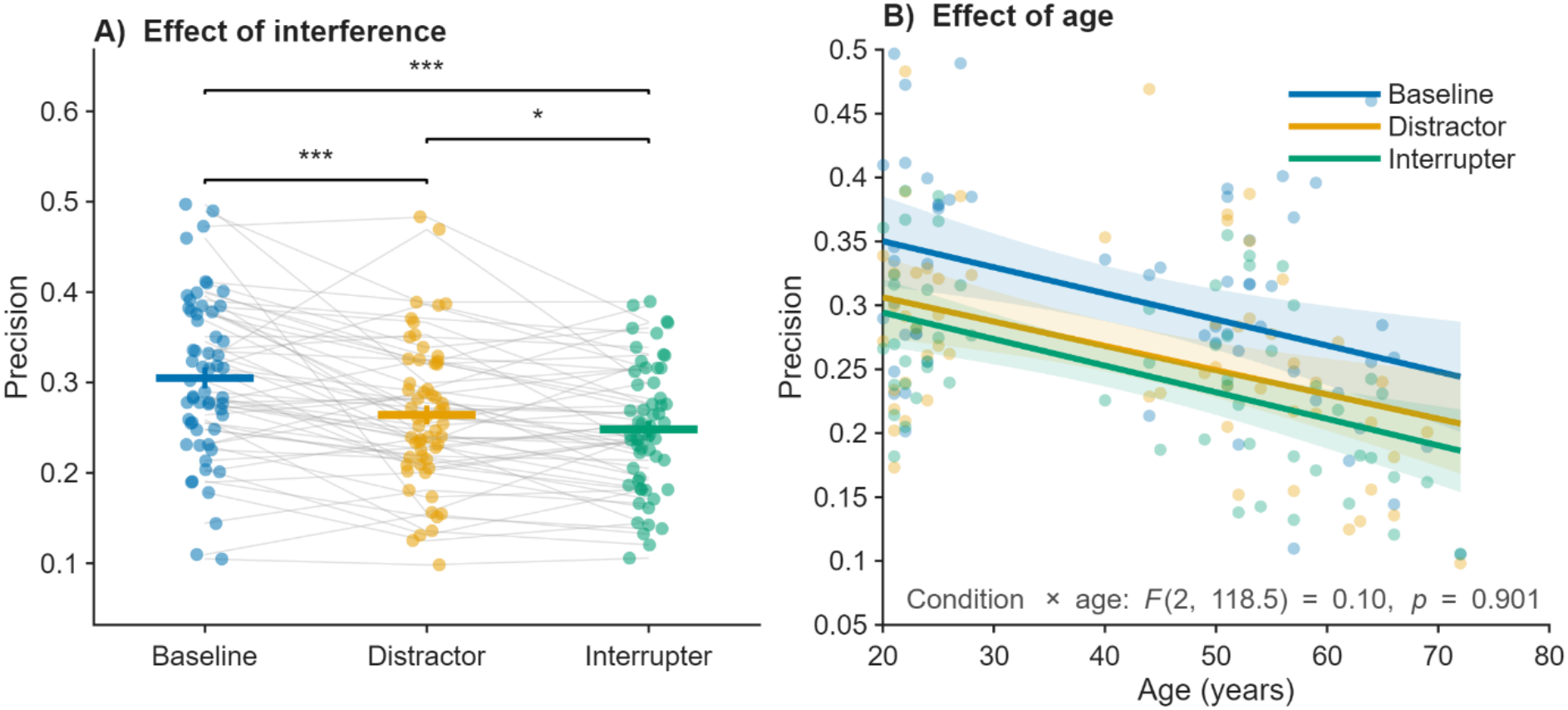
Auditory working memory performance across conditions and age. **A)** Performance in the Baseline (Blue), Distractor (Orange) and Interrupter (Green) conditions. Asterisk indicates FDR-corrected model-based contrasts (* *p* < .05; *** *p* < .001) **B)** Performance as a function of age for each condition. Lines show least-squares regression fits with 95% confidence bands.

Precision also decreased with age (b = −0.0021 per year, SE = 0.0005, t(60.3) = −4.57, p < .001), whereas the condition × age interaction was not significant, F(2, 118.5) = 0.10, p = .901, indicating that the age-related decline was similar across conditions (Figure 3B). Performance was moderately consistent within participants across conditions (ICC = .65): participants who performed well in one condition tended to perform well in the others. This is relevant for the interpretation of the interference costs, because difference scores remove this stable between-participant variance (see Discussion).

### The age effect is not explained by peripheral hearing sensitivity

Better-ear PTA increased strongly with age (r = .77, p < .001; Figure 1C). To test whether the age effect could be explained by hearing sensitivity, PTA was added to the model as a covariate. The age effect decreased slightly (from b = −0.0021 to b = −0.0017 per year) but remained significant (SE = 0.0007, t(60.7) = −2.30, p = .025). PTA itself did not predict precision (b = −0.0012, SE = 0.0015, p = .441) and did not interact with condition, F(2, 118.5) = 0.08, p = .921. This result should be interpreted with caution, given the strong correlation between age and PTA and the range of hearing thresholds in our sample (no worse than mild hearing loss).

### Auditory working memory costs are unrelated to age, hearing sensitivity and speech-in-noise perception

We first examined whether Baseline AWM precision was associated with speech-in-noise performance; it was not (r = .00, p = .979). Neither interference cost, calculated as Baseline minus interference-condition precision, was associated with age (Distractor cost: r = −.04, p = .784, FDR-p = .835; Interrupter cost: r = .04, p = .750, FDR-p = .835; Figure 4A, D), consistent with the absent condition × age interaction. Neither cost was associated with PTA (Distractor cost: r = .06, p = .665, FDR-p = .835; Interrupter cost: r = .18, p = .176, FDR-p = .835; Figure 4B, E) or with HINT threshold (Distractor cost: r = −.03, p = .835, FDR-p = .835; Interrupter cost: r = −.13, p = .349, FDR-p = .835; Figure 4C, F).

**Figure 4.**
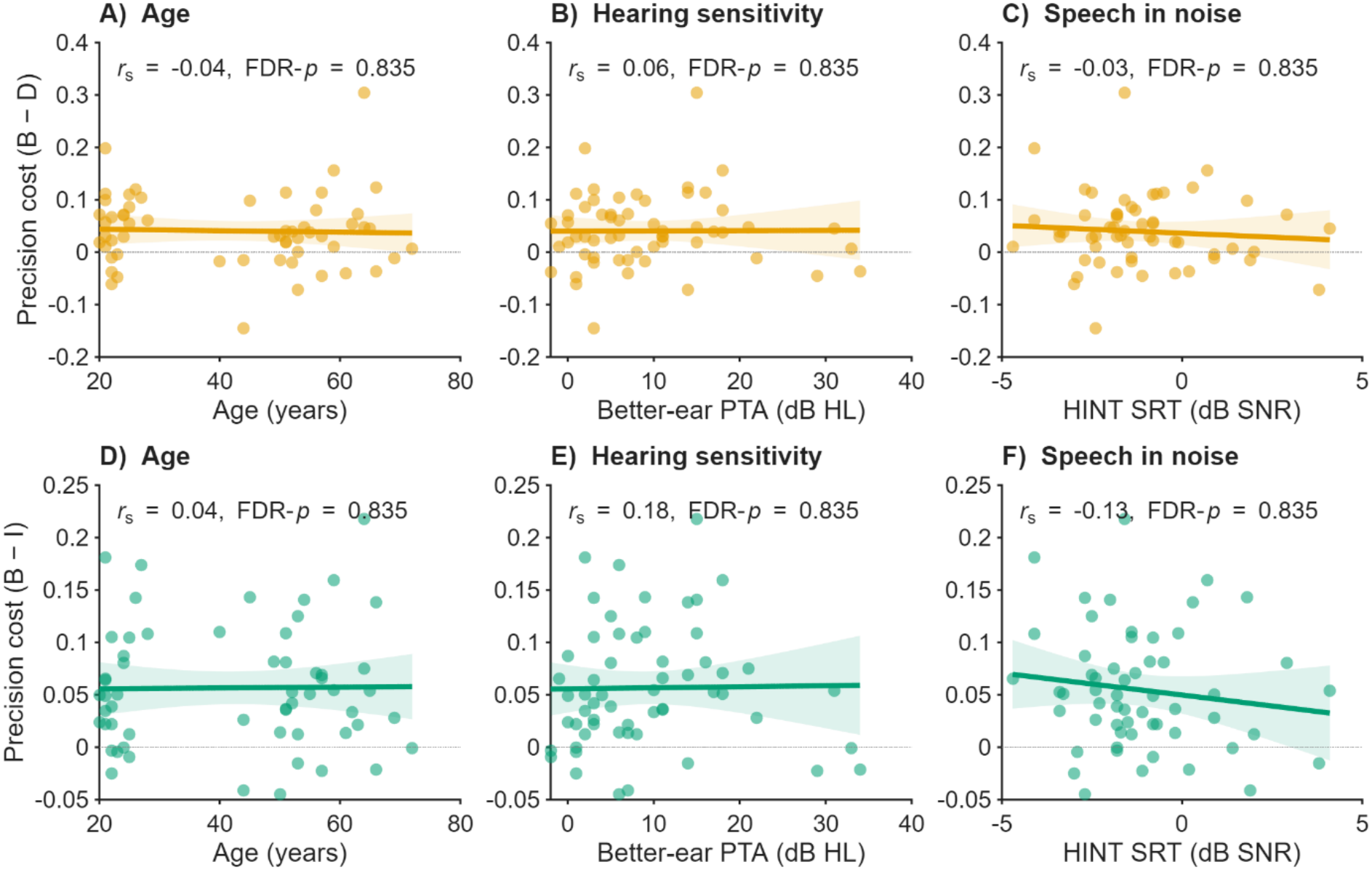
Auditory working memory costs in relation to age, hearing sensitivity and HINT. Costs were calculated as Baseline performance minus performance in the Distractor condition (top row, orange) or the Interrupter condition (bottom row, green).

## Discussion

In this study, we examined how auditory interference affects auditory working memory (AWM), using an amplitude-modulation (AM) memory task, and whether aging alters these effects. We found that both types of interference reduced AWM performance. In the interruption condition, listeners had to monitor and respond to a pure tone embedded in the intervening AM sound, whereas in the distraction condition, they were instructed to ignore the intervening AM sound. AWM performance declined with age across all conditions; however, the costs of distraction and interruption did not differ significantly across the adult lifespan. Thus, older participants performed worse overall, but the interference costs were similar across age groups. The age-related decline in AWM performance remained after accounting for peripheral hearing sensitivity. Finally, neither baseline AWM performance nor interference costs were related to speech-in-noise perception in our sample.

### Interruption is more disruptive than distraction

Previous work shows that both types of interference reduced working memory performance in auditory and visual domains (Clapp et al., 2010; Clapp and Gazzaley, 2012; Mishra et al., 2013). Consistent with this, we found that both types of interference reduced AWM performance, and interruption was more disruptive than distraction. This is in line with the idea that the memory representation is thought to be maintained while the irrelevant stimulus is suppressed in distraction. During interruption, attention is redirected to the secondary task (easy pure tone detection in our design), so the representation must be reactivated once that the secondary task is completed (Clapp et al., 2010).

Although AWM precision (performance) was lower in the Interrupter than in the Distractor condition, the size of the two steps differed. Precision dropped substantially from the Baseline to the Distractor condition (by 0.041), but only slightly further from the Distractor to the Interrupter condition (by 0.016, but still significant). Because the Distractor and Interrupter conditions contained the same intervening AM sound and differed only in whether listeners had to respond to it, this pattern indicates that most of the disruption arose from the presence of the intervening sound itself, and that the additional demand to respond to it produced a smaller, though still significant, further cost. One possible explanation is that interference was partly driven by the acoustic similarity between the intervening AM sound and AM sound held in working memory for matching task. However, this robust distraction cost contrasts with Zickerick et al. (2020), who used a continuous number task in which participants response whether the sum of the current and the preceding digit was odd or even, so that each digit had to be held in working memory across trials. When single letters intervened during this maintenance, performance was not impaired by distraction and was even improved following distractions. They attributed this to the low similarity between interfering and task-relevant stimuli and to participants’ foreknowledge of the interference type. Our conditions were also block-by-block, and the interrupter task (tone detection) was random during the task, suggesting that foreknowledge alone was insufficient to prevent distraction costs. Unlike the distractors used by Zickerick et al. (2020), however, our intervening AM sound shared the sensory dimension of the remembered sound. Similarity between interfering and memorised sounds is a well-established determinant of interference in auditory memory (Deutsch, 1970; Tollefsrud et al., 2024), and Mishra et al. (2013) likewise observed distraction costs when a tone intervened during memory for frequency sweeps. Our distraction cost may therefore reflect not only attentional capture but also interference with the stored representation itself.

Two further ideas may explain why the additional cost of interruption was relatively small. First, the secondary task was easy. Listeners only had to detect a clearly audible 1-kHz tone embedded in the intervening AM noise, which may have required little reallocation of attention away from the memory representation. Second, the distraction caused by the intervening sound may already have substantially reduced performance, leaving less room for further deterioration.

### Aging reduces AWM performance but not its changes with interferences

Lad et al. (2024) previously used a paradigm similar to our baseline condition and reported age-related declines in AWM performance, consistent with other studies showing that memory, including auditory memory, declines with age (Bopp and Verhaeghen, 2005; Füllgrabe et al., 2015; Bianco and Chait, 2023). In line with this literature, we also observed poorer AWM performance with increasing age. However, the costs of distraction and interruption did not vary across the age range.

Interestingly, these results do not support our expectation. According to the inhibitory deficit account, aging can reduce cognitive inhibition, the ability to prevent irrelevant information from entering or remaining in WM (Hasher and Zacks, 1988). Studies of visual working memory for faces and scenes have supported this view. Older adults fail to suppress the neural processing of distractors (Gazzaley et al., 2005, 2008). After an interruption, they have difficulty disengaging from the secondary task and re-establishing the network that maintains the memory (Clapp et al., 2011). Behaviourally, older adults are more impaired by both types of interference (Clapp and Gazzaley, 2012). Our results instead closely match those of Mishra et al. (2013), who found that distraction and interruption degraded auditory and visual working memory to a similar extent in younger and older adults, and that the neural signature of attention to the interfering stimuli was preserved with age. They proposed that age-related vulnerability to interference may be limited to complex object stimuli, at least at low memory loads. Notably, however, unlike Mishra et al. (2013), we also observed an overall age-related decline in auditory working memory in the baseline condition. In their no interference condition, there was not age difference in auditory task, whereas in our study there was. This suggests that the age effect we observed may arise, at least in part, from how precisely the AM rate is encoded, rather than from how it is maintained against interference.

Several features of the task may have limited the expression of age-related interference effects. First, only a single item had to be maintained. Older adults may be able to compensate for reduced inhibitory control by allocating additional resources when memory load is low, but this compensation may no longer be possible when several items must be maintained. Second, conditions were presented in blocks, so listeners knew in advance whether interference would occur. As Zickerick et al. (2020) suggested, such foreknowledge may allow resources to be prepared, and older adults might benefit from this as much as younger adults.

### Age-related decline in AWM task is not explained by audibility

One idea is that because better-ear PTA increased strongly with age, the age-related decline in AWM precision could reflect reduced audibility rather than a change in auditory working memory itself. However, we found that when PTA was added to the model, the age effect decreased only slightly (from b = −0.0021 to b = −0.0017 per year) and remained significant, whereas PTA itself did not predict precision or interact with condition. This could be related to two reasons. First, hearing sensitivity in our sample was largely within the normal range (mean better-ear PTA = 9.2 dB HL). Second, the memorised stimuli were broadband noises presented well above threshold, so their audibility is unlikely to have been limited by participants’ hearing thresholds.

### None of the working memory performance related to speech-in-noise perception

Neither baseline AWM performance nor the interference costs were associated with HINT thresholds. Some studies have reported weak or non-significant relationships between working memory and speech-in-noise performance (Füllgrabe and Rosen, 2016; Giroud et al., 2021; Bianco and Chait, 2023; Davidson and Souza, 2024; DiNino et al., 2025), whereas others have reported significant associations (Akeroyd, 2008; Dryden et al., 2017; Lad et al., 2020, 2024; Benzaquén et al., 2025; Colak et al., 2026). These inconsistencies have been attributed to differences in listener characteristics, the demands of the speech-in-noise task, and the working-memory measures used. Even large multilab studies with a shared protocol do not guarantee that the same construct is being measured (Román-Caballero et al., 2026). Each of these may help explain the present null result.

First, the contribution of working memory has been proposed to become more apparent with increasing age and hearing difficulty (Akeroyd, 2008; Füllgrabe and Rosen, 2016). Consistent with this, Lad et al. (2024) reported an association between auditory memory and speech-in-noise perception in a sample of older adults (50–86 years), most of whom had worse hearing thresholds than our sample. Benzaquén et al. (2025) and Colak et al. (2026) also found robust associations using a closely related memory task in large population-based samples spanning 18–81 years. However, a large proportion of our participants were young adults (aged 20–29 years), only 11 were aged 60 years or older and hearing was largely within the clinically normal range. In this respect, our sample partly resembles the young normal-hearing listeners in whom Füllgrabe and Rosen (2016) found no association between working memory and speech-in-noise perception, and the relatively small number of older listeners may have limited our ability to detect an association that emerges with advancing age.

Second, the memory demands of the speech-in-noise task may be critical. In the studies reporting associations with auditory working memory (Lad et al., 2024; Benzaquén et al., 2025; Colak et al., 2026), sentence-level speech-in-noise perception was assessed with Oldenburg-type matrix sentences presented in multi-talker babble. These sentences have a fixed five-word structure (name–verb–number–adjective–noun), are semantically unpredictable, and require listeners to retain all five words before selecting each from a response matrix. HINT, in contrast, uses short, meaningful sentences of two to five words that are repeated immediately, allowing listeners to rely on sentence context and placing relatively little demand on memory. Consistent with this interpretation, when Lad et al. (2024) presented digits in noise, performance was best predicted by hearing thresholds and dichotic pitch perception, and auditory memory did not improve the model; the authors attributed this to the shorter duration of digit trials, which may place less demand on auditory memory. Indeed, the memory task in our design may better explain this mismatch. Our retention interval (6.75 s), extended to accommodate types of interference, was considerably longer than in those studies (2–4 s). Performance therefore likely depended more on maintaining the representation over several seconds, a demand that may go beyond that of HINT, which is considerably less memory-demanding than the matrix-sentence tasks used in previous studies (Lad et al., 2024; Benzaquén et al., 2025; Colak et al., 2026). Moreover, Bianco and Chait (2023) found no shared variance between speech perception and auditory sensory memory in a large cohort of younger and older listeners, using a speech task deliberately designed to have low semantic and memory demands. They concluded that previously reported links between working memory and speech-in-noise perception may reflect the executive and linguistic demands of the speech tasks used, rather than the short-term retention of sound itself.

Finally, we asked whether working memory measured under interference, which more closely resembles everyday listening, would explain speech-in-noise performance beyond working memory measured at Baseline. In the interference conditions, listeners had to keep the target in mind while ignoring, or responding to, an intervening sound, and therefore had to control their attention to protect the memory representation. This executive component of working memory is of the kind that Bianco and Chait (2023) suggested may underlie previously reported links between working memory and speech-in-noise perception. Nevertheless, neither the distraction nor the interruption cost as associated with HINT thresholds. As discussed above, this may partly reflect the limited memory demands of the HINT. In addition, although the costs directly index individual differences in vulnerability to interference, difference scores combine the measurement error of both conditions. Because precision (outcome of AWM) was highly correlated across conditions (ICC = .65), the costs are likely to be less reliable than precision in each condition alone, which may have limited their ability to predict speech-in-noise performance. Future studies combining interference-based working-memory measures with speech-in-noise tasks of higher memory and attentional demand, such as matrix sentences or competing-talker paradigms, would provide a stronger test of whether resistance to interference contributes to everyday listening.

## Limitations

Several limitations should be noted. First, some studies have reported age-related declines in sensitivity to amplitude and frequency modulation in listeners with normal audiograms (Füllgrabe et al., 2015; Wallaert et al., 2016), such declines could reduce the precision with which the AM rate is encoded, independently of working memory.

Second, participants were not sampled uniformly across the age range. A large proportion were young adults (40% aged 20–29 years), no participants were aged 30–39, and only 11 were aged 60 years or older, so the continuous age effect is informed mainly by the two ends of the range. Together with the modest sample size (N = 60), this limited our ability to detect small age-related differences in interference costs or small associations with speech-in-noise perception.

## Conclusion

Auditory interference reduced the performance of auditory working memory for amplitude-modulation rate, and interruption was more disruptive than distraction, although most of the disruption arose from the intervening AM sound itself. AWM performance declined with age, but the costs of distraction and interruption were comparable across the adult lifespan, and the age effect was not explained by audiometric thresholds. These findings suggest that aging reduces the performance of auditory working memory, without increasing its vulnerability to interference. Importantly neither AWM precision nor its vulnerability to interference was related to the perception of short, meaningful sentences in noise.

## Acknowledgements

We thank all participants who volunteered and contributed to this study.

## Data sharing

The data that support the findings of this study are available upon request from corresponding authors

## References

Akeroyd, M.A. (2008). Are individual differences in speech reception related to individual differences in cognitive ability? A survey of twenty experimental studies with normal and hearing-impaired adults. International journal of audiology 47(sup2), S53–S71.

Baddeley, A. (2003). Working memory: looking back and looking forward. Nat Rev Neurosci 4(10), 829–839. doi: 10.1038/nrn1201.

Baddeley, A. (2012). Working memory: theories, models, and controversies. Annu Rev Psychol 63, 1–29. doi: 10.1146/annurev-psych-120710-100422.

Benzaquén, E., Çolak, H., Guo, X., Lad, M., Rushton, S.P., and Griffiths, T.D. (2025). Auditory-cognitive contributions to speech-in-noise perception determined with structural equation modelling of a large sample. Scientific Reports 15(1), 34915. doi: 10.1038/s41598-025-18800-6.

Bianco, R., and Chait, M. (2023). No link between speech-in-noise perception and auditory sensory memory – evidence from a large cohort of older and younger listeners. Trends Hear 27, 23312165231190688. doi: 10.1177/23312165231190688.

Bopp, K.L., and Verhaeghen, P. (2005). Aging and verbal memory span: a meta-analysis. J Gerontol B Psychol Sci Soc Sci 60(5), P223–233. doi: 10.1093/geronb/60.5.p223.

British Society of Audiology (2018). Recommended procedure: Pure-tone air-conduction and bone-conduction threshold audiometry with and without masking

Cekic, S., and Sennaroglu, G. (2008). The Turkish hearing in noise test. Int J Audiol 47(6), 366–368. doi: 10.1080/14992020802056027.

Clapp, W.C., Rubens, M.T., Sabharwal, J., and Gazzaley, A. (2011). Deficit in switching between functional brain networks underlies the impact of multitasking on working memory in older adults. Proc Natl Acad Sci U S A 108(17), 7212–7217. doi: 10.1073/pnas.1015297108.

Clapp, W.C., and Gazzaley, A. (2012). Distinct mechanisms for the impact of distraction and interruption on working memory in aging. Neurobiol Aging 33(1), 134–148. doi: 10.1016/j.neurobiolaging.2010.01.012.

Clapp, W.C., Rubens, M.T., and Gazzaley, A. (2010). Mechanisms of working memory disruption by external interference. Cereb Cortex 20(4), 859–872. doi: 10.1093/cercor/bhp150.

Colak, H., Benzaquén, E., Guo, X., Lad, M., Sedley, W., and Griffiths, T.D. (2026). Auditory Working Memory Mediates the Relationship Between Musical Sophistication and Speech-In-Noise Perception. Trends in Hearing 30, 23312165261476429. doi: 10.1177/23312165261476429.

Davidson, A., and Souza, P. (2024). Relationships Between Auditory Processing and Cognitive Abilities in Adults: A Systematic Review. J Speech Lang Hear Res 67(1), 296–345. doi: 10.1044/2023_jslhr-22-00716.

Deutsch, D. (1970). Tones and Numbers: Specificity of Interference in Immediate Memory. Science 168(3939), 1604–1605. doi: doi:10.1126/science.168.3939.1604.

DiNino, M., Crowell, J., Kloiber, I., and Polonenko, M.J. (2025). The relationship between auditory brainstem responses, cognitive ability, and speech-in-noise perception among young adults with normal hearing thresholds. Hear Res 460, 109243. doi: 10.1016/j.heares.2025.109243.

Dryden, A., Allen, H.A., Henshaw, H., and Heinrich, A. (2017). The Association Between Cognitive Performance and Speech-in-Noise Perception for Adult Listeners: A Systematic Literature Review and Meta-Analysis. Trends Hear 21, 2331216517744675. doi: 10.1177/2331216517744675.

Füllgrabe, C., Moore, B.C.J., and Stone, M.A. (2015). Age-group differences in speech identification despite matched audiometrically normal hearing: contributions from auditory temporal processing and cognition. Front Aging Neurosci 6, 347. doi: 10.3389/fnagi.2014.00347.

Füllgrabe, C., and Rosen, S. (2016). Investigating the Role of Working Memory in Speech-in-noise Identification for Listeners with Normal Hearing. Adv Exp Med Biol 894, 29–36. doi: 10.1007/978-3-319-25474-6_4.

Gazzaley, A., Clapp, W., Kelley, J., McEvoy, K., Knight, R.T., and D’Esposito, M. (2008). Age-related top-down suppression deficit in the early stages of cortical visual memory processing. Proc Natl Acad Sci U S A 105(35), 13122–13126. doi: 10.1073/pnas.0806074105.

Gazzaley, A., Cooney, J.W., Rissman, J., and D’Esposito, M. (2005). Top-down suppression deficit underlies working memory impairment in normal aging. Nature Neuroscience 8(10), 1298–1300. doi: 10.1038/nn1543.

Gazzaley, A., and Nobre, A.C. (2012). Top-down modulation: bridging selective attention and working memory. Trends Cogn Sci 16(2), 129–135. doi: 10.1016/j.tics.2011.11.014.

Giroud, N., Keller, M., and Meyer, M. (2021). Interacting effects of frontal lobe neuroanatomy and working memory capacity to older listeners’ speech recognition in noise. Neuropsychologia 158, 107892. doi: 10.1016/j.neuropsychologia.2021.107892.

Gordon-Salant, S., and Cole, S.S. (2016). Effects of age and working memory capacity on speech recognition performance in noise among listeners with normal hearing. Ear and hearing 37(5), 593–602.

Hasher, L., and Zacks, R. (1988). Working Memory, Comprehension, and Aging: A Review and a New View. The Psychology of Learning and Motivation 22, 193–225. doi: 10.1016/S0079-7421(08)60041-9.

Jost, K., Bryck, R.L., Vogel, E.K., and Mayr, U. (2011). Are old adults just like low working memory young adults? Filtering efficiency and age differences in visual working memory. Cereb Cortex 21(5), 1147–1154. doi: 10.1093/cercor/bhq185.

Kim, S., Choi, I., Schwalje, A.T., Kim, K., and Lee, J.H. (2020). Auditory Working Memory Explains Variance in Speech Recognition in Older Listeners Under Adverse Listening Conditions. Clin Interv Aging 15, 395–406. doi: 10.2147/cia.S241976.

Kraus, N., Strait, D.L., and Parbery-Clark, A. (2012). Cognitive factors shape brain networks for auditory skills: spotlight on auditory working memory. Annals of the New York Academy of Sciences 1252(1), 100–107.

Lad, M., Holmes, E., Chu, A., and Griffiths, T.D. (2020). Speech-in-noise detection is related to auditory working memory precision for frequency. Scientific Reports 10(1), 13997. doi: 10.1038/s41598-020-70952-9.

Lad, M., Taylor, J.-P., and Griffiths, T.D. (2024). The contribution of short-term memory for sound features to speech-in-noise perception and cognition. Hearing Research 451, 109081. doi: 10.1016/j.heares.2024.109081.

Leiva, A., Andrés, P., and Parmentier, F.B.R. (2021). Aging Increases Cross-Modal Distraction by Unexpected Sounds: Controlling for Response Speed. Frontiers in Aging Neuroscience Volume 13–2021. doi: 10.3389/fnagi.2021.733388.

Ma, W.J., Husain, M., and Bays, P.M. (2014). Changing concepts of working memory. Nat Neurosci 17(3), 347–356. doi: 10.1038/nn.3655.

Mishra, J., Zanto, T., Nilakantan, A., and Gazzaley, A. (2013). Comparable mechanisms of working memory interference by auditory and visual motion in youth and aging. Neuropsychologia 51(10), 1896–1906. doi: 10.1016/j.neuropsychologia.2013.06.011.

Román-Caballero, R., Başkent, D., Caclin, A., Ferreri, L., Fiveash, A., François, C., et al. (2026). Common Evidence, Multiple Interpretations: Commentaries on a Multilab Study on Musicians’ Short-Term Memory. Advances in Methods and Practices in Psychological Science 9(2), 25152459261445951. doi: 10.1177/25152459261445951.

Rönnberg, J., Holmer, E., and Rudner, M. (2019). Cognitive hearing science and ease of language understanding. International Journal of Audiology 58(5), 247–261. doi: 10.1080/14992027.2018.1551631.

Rönnberg, J., Lunner, T., Zekveld, A., Sörqvist, P., Danielsson, H., Lyxell, B., et al. (2013). The Ease of Language Understanding (ELU) model: theoretical, empirical, and clinical advances. Frontiers in Systems Neuroscience Volume 7 - 2013. doi: 10.3389/fnsys.2013.00031.

Tollefsrud, M.A., Joyner, C.N., Zakrzewski, A.C., and Wisniewski, M.G. (2024). Not fully remembered, but not forgotten: interfering sounds worsen but do not eliminate the representation of pitch in working memory. *Attention, Perception*, & Psychophysics 86(3), 855–865. doi: 10.3758/s13414-024-02845-2.

Wallaert, N., Moore, B.C.J., and Lorenzi, C. (2016). Comparing the effects of age on amplitude modulation and frequency modulation detection. J Acoust Soc Am 139(6), 3088–3096. doi: 10.1121/1.4953019.

Yeend, I., Beach, E.F., and Sharma, M. (2019). Working Memory and Extended High-Frequency Hearing in Adults: Diagnostic Predictors of Speech-in-Noise Perception. Ear Hear 40(3), 458–467. doi: 10.1097/aud.0000000000000640.

Zickerick, B., Thönes, S., Kobald, S.O., Wascher, E., Schneider, D., and Küper, K. (2020). Differential effects of interruptions and distractions on working memory processes in an ERP study. Front Hum Neurosci 14, 84. doi: 10.3389/fnhum.2020.00084.

